# The *Candida albicans* transcription factor Bcr1 governs hyphal morphogenesis in human saliva

**DOI:** 10.64898/2026.12.06.771813

**Authors:** Rohan S. Wakade, Juraj Kramara, Xiaolei Li, Laura C. Ristow, Hyun Koo, Damian J. Krysan

## Abstract

*Candida albicans* is a common cause of diseases of the oral cavity including diseases of the mucosae such as oropharyngeal candidiasis or thrush, denture stomatitis, and severe childhood caries related to interkingdom biofilms. Saliva is a key component of the oral environment and is a complex fluid which is biochemically distinct from fluids found in other *C. albicans* niches such as the genitourinary tract and lower sections of the gastrointestinal tract. The role of a specific niche or host environment in the regulation and expression of *C. albicans* virulence traits is becoming more widely recognized. Hyphal morphogenesis is one of the most intensely studied *C. albicans* virulence trait and its regulation is highly dependent on environmental cues. Therefore, we compared the dynamics and transcriptional responses of saliva-induced *C. albicans* hypha formation to hypha induced by serum-supplemented tissue culture medium, a widely used induction medium thought to mimic other host conditions. We found that while the tempo of hypha induction is similar in the two conditions, the elongation phase observed in saliva is reduced leading to much shorter hypha than those formed in tissue culture media. Accordingly, the expression of the elongation regulators Hgc1 and Ume6 were reduced. We also found that Bcr1, a transcription factor which positively regulates hyphal morphogenesis in specific clinical isolates, is required for saliva-induced hypha formation in multiple clinical isolates. We further show that Bcr1 governs saliva-induced hyphal morphogenesis through a novel transcription factor circuit involving Brg1 and Rim101.

**Importance:** *Candida albicans* is one of the most causes of fungal-associated oral diseases in humans. The ability of *C. albicans* to cause disease is linked to its morphological transition between yeast and filamentous forms. The regulation of this transition is influenced by the specific environment. Here, we characterized hypha formation in human saliva, a critical component of the oral environment. We identified a transcription factor Bcr1 which regulates hypha formation in saliva but not in other host-like media through a novel regulatory circuit. Therefore, these data provide insights into how C. albicans adapts to different niches in the host.

## Introduction

*Candida albicans* is part of the human mycobiome in the gastrointestinal tract including the oral cavity and also one of the most common causes of human fungal disease in both immunocompetent and immunocompromised people (1). Invasive candidiasis involving the bloodstream and deep organs complicates complex medical conditions and procedures such as abdominal surgery, cancer chemotherapy, and hematopoietic stem cell transplant (2). Mucosal disease occurs in both immunocompetent and immunocompromised patients (3). In the oral cavity, *C. albicans* causes mucosal diseases referred to as oropharyngeal candidiasis (OPC) or thrush (3). Denture stomatitis is one of the most common manifestations of oral candidiasis (4). *C. albicans*-bacterial interkingdom biofilms are associated with severe childhood caries and which frequently results in surgical tooth extraction (5).

The effect of different physiological niches on the regulation of *C. albicans* virulence-associated traits and pathogenic processes has become more widely recognized in recent years. In response, in vitro studies of *C. albicans* virulence traits in medium and conditions designed to model host niches have been increasing (6). Accordingly, *C. albicans* infections of the oral cavity are distinguished from other forms of candidiasis is that saliva makes up a substantial portion of the environmental milieu in this niche. Saliva is complex fluid with a wide range of biologically active components and its biochemical composition is quite distinct from media typically used to study *C. albicans* in vitro (7). One of the most important *C. albicans* virulence traits is its ability to undergo a morphogenic transition from yeast-to-filamentous (hyphae and pseudohyphae) forms (8). This transition if required for disease in many niches and is critically involved in *C. albicans* biofilm formation (9). Mucosal, dental-associated, and interkingdom biofilms play central roles in the pathogenesis of oral disease (3, 4, 10). Accordingly, filamentation and biofilm formation contribute to the development of oral candidiasis but their roles differ with respect to mucosal and tooth-associated communities and diseases.

We previously reported that transcription factors well known to regulate *C. albicans* hyphae formation in standard in vitro conditions (e.g., Efg1, Brg1, and Tec1) were also required for whole saliva (WS)-induced hyphae formation (11). Surprisingly, deletion of the transcription factor *BCR1* also reduced hyphae formation in WS. Bcr1 is a transcription factor that has been shown to govern in vitro and in vivo biofilm formation (12) and virulence in oropharyngeal candidiasis (13). However, Bcr1 appeared to play little role in hyphal morphogenesis under standard in vitro induction conditions using strains generated in the SC5314 reference background (14). The Mitchell lab reported that *BCR1* was required for hyphae formation under standard conditions in some but not all *C. albicans* clinical isolates (15). Based on these observations, it appears that Bcr1 plays an environmentally contingent role in *C. albicans* hyphal morphogenesis.

Our previous observations regarding Bcr1 (11) raised three questions regarding filamentation in WS. First, how did the temporal dynamics of WS-induced filamentation compare to standard RPMI tissue culture medium supplemented with 10% serum (RPMI)-induced filamentation? Second, how does the transcriptional profile of hyphae induced in WS compare to RPMIS? Third, what genes regulated by Bcr1 contribute to its role in governing hyphae formation in WS? Here, we report the transcriptional and morphological differences between hyphal morphogenesis in standard RPMI supplemented with 10% serum (RPMIS) and WS. We also demonstrate that Bcr1 governs *C. albicans* filamentation in multiple strain backgrounds through a transcriptional circuit that involves Rim101 and Brg1.

## Results

### Time course of hyphal induction in whole saliva compared to tissue culture medium supplemented with serum

*C. albicans* hyphal morphogenesis can be divided into two stages: initiation and maintenance/elongation (16, 17). We, therefore, asked if whole saliva (WS) affected the timing of either phase. To do so, we inoculated overnight cultures of *C. albicans* reference strain SN425 into commercially sourced WS (pH 7.0) at 37°C or RPMIS (pH 7.2). After 45 min induction, there is no difference in the proportion of early hyphae or germ tubes formed in the two conditions (Fig. 1A&B) nor does the proportion change at 90 min or 240 min. Thus, *C. albicans* initiates the yeast-to-hyphal transition with similar temporal dynamics in both WS and RPMIS. Consistent with that conclusion, the hyphal length is similar at the 45min and 90min time points (Fig. 1C). After 240 min, the hypha formed in WS are half as long as those induced by RPMIS. Therefore, hyphal initiation is similar in the two media but hyphal maintenance/elongation phase appears to be shorter in WS.

**Figure 1.**
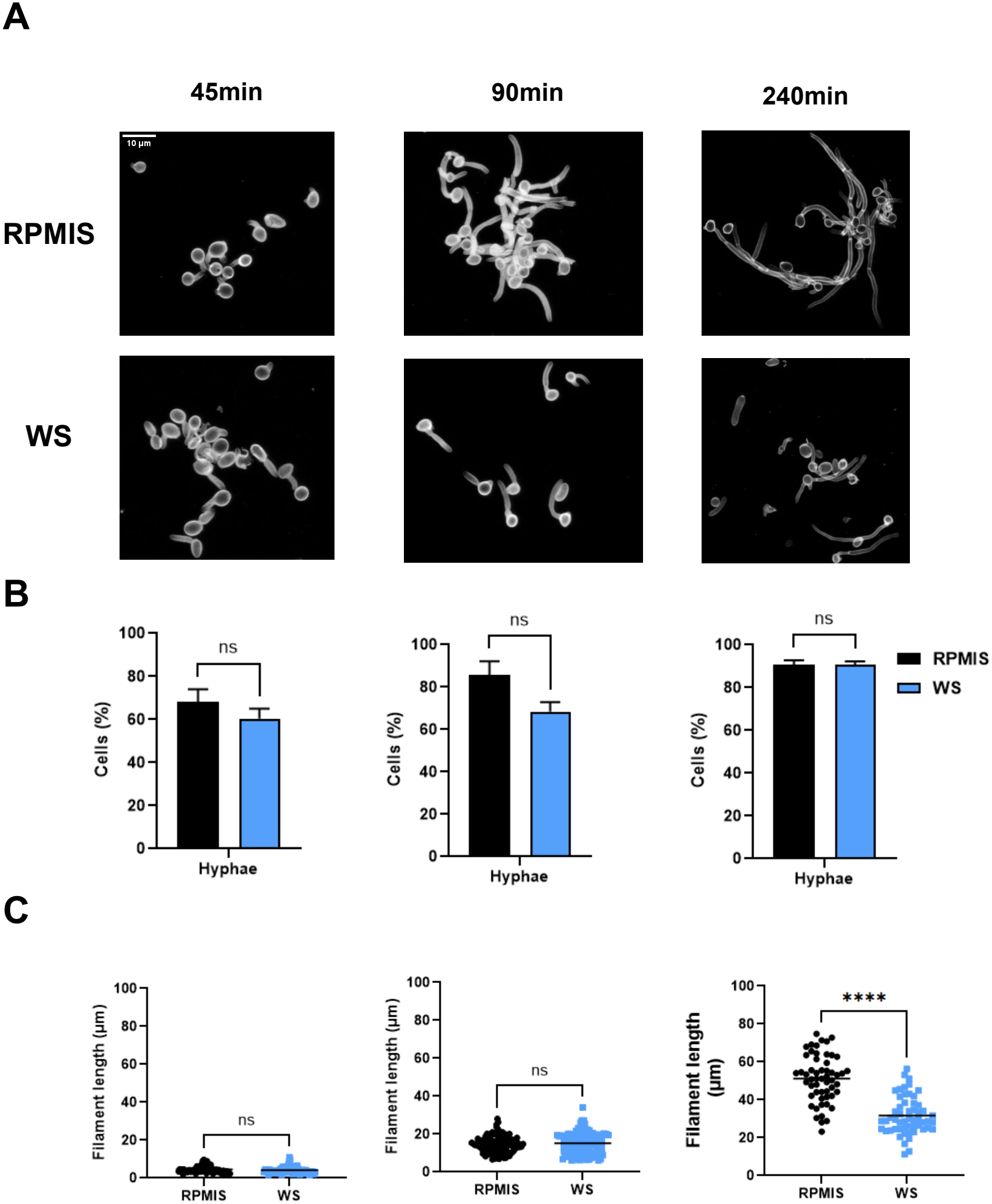
Time course of *C. albicans* filamentation in whole saliva and RPMI supplemented with 10% bovine calf serum. A. *C. albicans* reference strain SN425 was induced with whole saliva (WS) or RPMI supplemented with 10% bovine calf serum (RPMIS) at 37°C. Cells were harvested at the indicated time points, fixed, stained with Calcofluor white, and imaged by light and fluorescence microscopy. B. The proportion of hyphal cells in the two media were determined as described in materials and methods. Bars indicate mean of three independent experiments with error bars indicating standard deviation. Statistical significance between groups was determined by Student’s t test with significance set at P <0.05. C. The hyphal length was determined. The data were pooled from three independent experiments. Statistical significance between groups was determined by Mann-Whitney U test.

### The transcriptional profile of *C. albicans* filamentation in WS is distinct from RPMIS

To gain insight into the differences between hyphal induction in RPMIS and WS, we compared the RNA-Seq-derived transcriptional profile of *C. albicans* WT reference strain induced to form hyphae for 4hr in human saliva (pH 7.0) at 37°C to RPMI supplemented with 10% bovine calf serum (pH 7.2). Total of 2368 genes were differentially expressed (± 1 log2, FDR<0.05, Wald Test) with 1239 genes upregulated and 1129 downregulated in HS relative to RPMI+10%serum (Fig. 2A, See Table S1 for full data set). GO term analysis (FungiDB, FDR < 0.05 Benjamini-Hochberg) indicated that genes from a wide range of biological processes were differentially expressed (Fig. 2B&C). Of particular note, the set of upregulated genes included carbohydrate transport, small molecule catabolism, fatty acid catabolism, acetate catabolism, and amino acid transport (Fig. 2B). In contrast, glucose metabolism, glycolysis, and ergosterol biosynthesis genes are downregulated (Fig. 2C). Taken together, these data indicate that the metabolic state of the cells in WS is dramatically different than in RPMI+10% serum.

**Figure 2.**
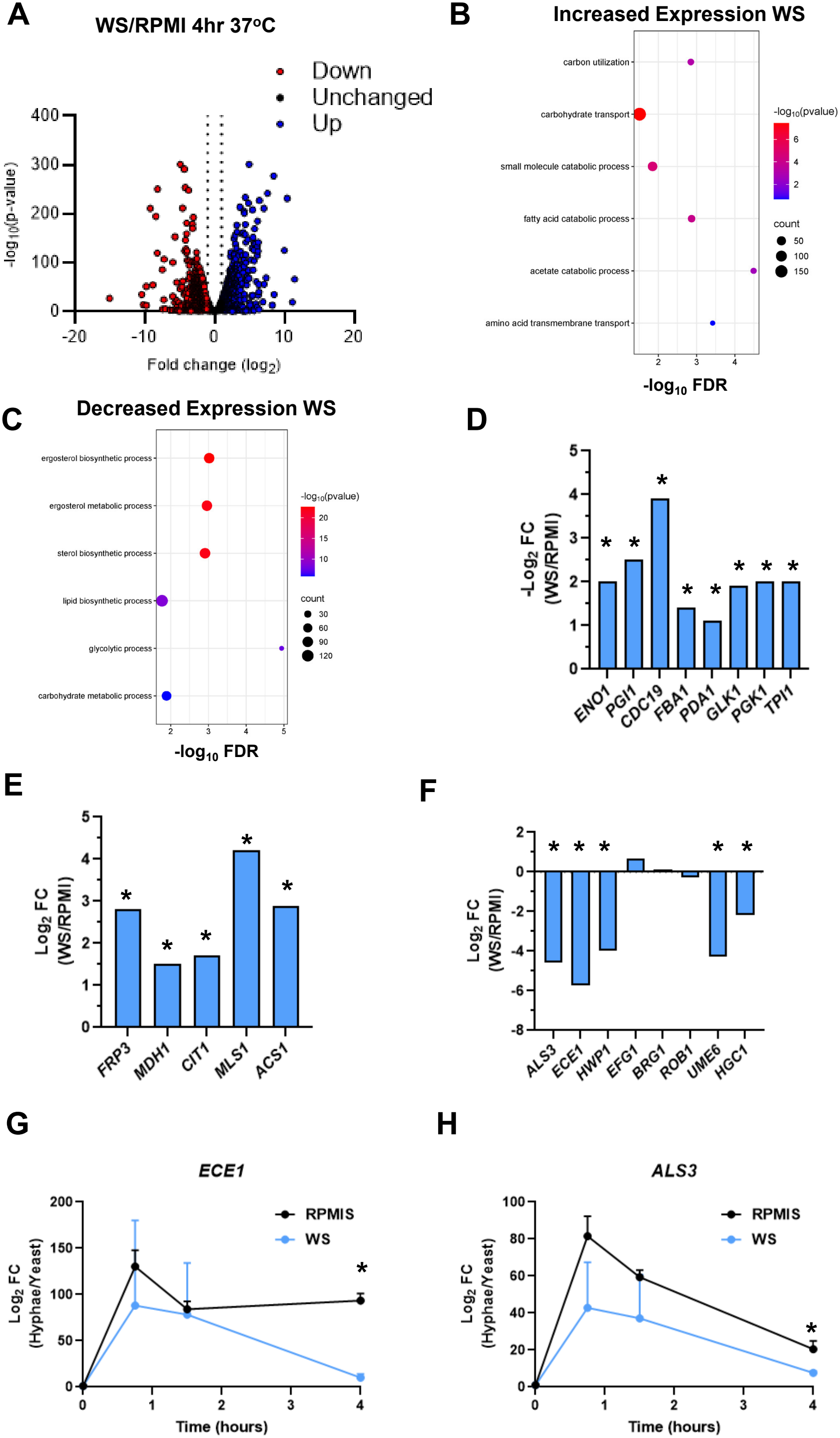
A comparison of the transcriptional profile of *C. albicans* filamentation in WS and RPMIS. A. Volcano plot of differentially indicating the genes differentially expressed between WS- and RPMIS-induced hyphae after 4hrs induction. Differentially expressed genes (DEG) were defined as ± log 1 fold-change WS/RPMIS with FDR <0.05). GO term analysis of DEGs up-regulated in WS (B) and down-regulated (C) using the FungiDB website. Gene specific expression values from the RNA seq data set for glycolytic genes (D), glyoxylate genes (E), hyphae-associated genes (F). * indicates an FDR <0.05. Expression of hyphae-specific genes *ECE1* (G) and *ALS3* (H) over the indicated time course of hyphal induction for WS and RPMIS. The values are mean of three independent experiments with error bars indicating the SEM. * indicates statistically significant (P <0.05) difference between WS and RPMIS samples.

WS typically contains >100-fold less glucose than serum in the fasted state (18), a difference that is recapitulated in tissue culture medium such as RPMI. This difference in glucose concentrations is a likely explanation for the decreased expression of glycolytic genes during filamentation in WS (Fig. 2D). The reduced expression of lipid and sterol biosynthesis (See Table S1) genes is also consistent with the cells mobilizing lipids such as fatty acids as carbon sources rather than storing energy in these molecules through biosynthesis. Acetate concentrations are much higher in WS compared to serum. Accordingly, the gene (*FRP3* aka Ato1/3; 19) that encodes the primary *C. albicans* acetate transporter is upregulated (Fig. 2E). The glyoxylate cycle is required for the cell to utilize two-carbon molecules in environments with low glucose (20). Accordingly, glyoxylate cycle genes (*MDH1*, *CIT1*, and *MLS1*) are expressed at higher levels in WS compared to RPMIS (Fig. 2E). Finally, expression of the gene encoding acetyl CoA synthetase 1 (*ACS1*, Fig. 2E) is also increased in WS. Acs1 is expressed in the presence of poor carbon sources and coverts acetate directly to acetyl CoA (20). Together, these data suggest that *C. albicans* utilizes acetate as an important carbon source during filamentation in saliva.

Next, we compared the expression of hyphae-specific genes (HSG) in RPMIS and WS. The expression of canonical virulence-associated HSGs such as *ECE1*, *ALS3*, and *HWP1* was lower in hyphae induced by WS compared to those induced by RPMIS (Fig. 2F). In contrast, the expression of positive transcriptional regulators of hyphal initiation was not biologically or statistically different between hyphae induced in the two media (Fig. 2F). The expression of *UME6* and *HGC1*, two genes required for hyphal maintenance (16), was reduced in WS hyphae relative to RPMI hyphae which is likely related to the shorter hyphal length observed for WS-induced hyphae (Fig. 1C).

To gain further insights into the distinctions in HSG gene expression in WS and RPMIS, we followed the expression of *ECE1* and *ALS3* over the same time course described above in Fig. 1. *ECE1* expression increased with similar tempo under both conditions; in WS, *ECE1* expression decreased from a peak at 45min while in RPMIS it remained elevated to 4hr (Fig. 2G). *ALS3* expression dynamics was similar under both conditions with no significant difference in expression until the 4hr point (Fig. 2H). The dynamics of hyphal induction in the two media are similar at the level of morphology (Fig. 1) and gene expression (Fig. 2G&H). The shorter hyphae, reduced expression of genes required for hyphal maintenance (*UME6* and *HGC1*), and lower expression of HSG at late time points together suggest that the hyphal program terminates earlier in WS compared to RPMIS.

### Bcr1 governs the formation of true hyphae in WS

We next compared the effect of *BCR1* deletion on morphogenesis in WS and RPMIS. In WS, loss of *BCR1* shifted the population from predominantly true hyphae toward yeast and pseudohyphae (Fig. 3A). Filamentous mutant cells showed features characteristic of pseudohyphae, including constriction at the mother–filament junction, a first septum at this junction, and curvilinear rather than parallel filament walls (21). In RPMIS, true hyphae remained the predominant morphology of the *bcr1*ΔΔ mutant (Fig. 3B). Thus, Bcr1 is required for the formation of true hyphae in WS but is dispensable for true hyphae formation in RPMIS.

**Figure 3.**
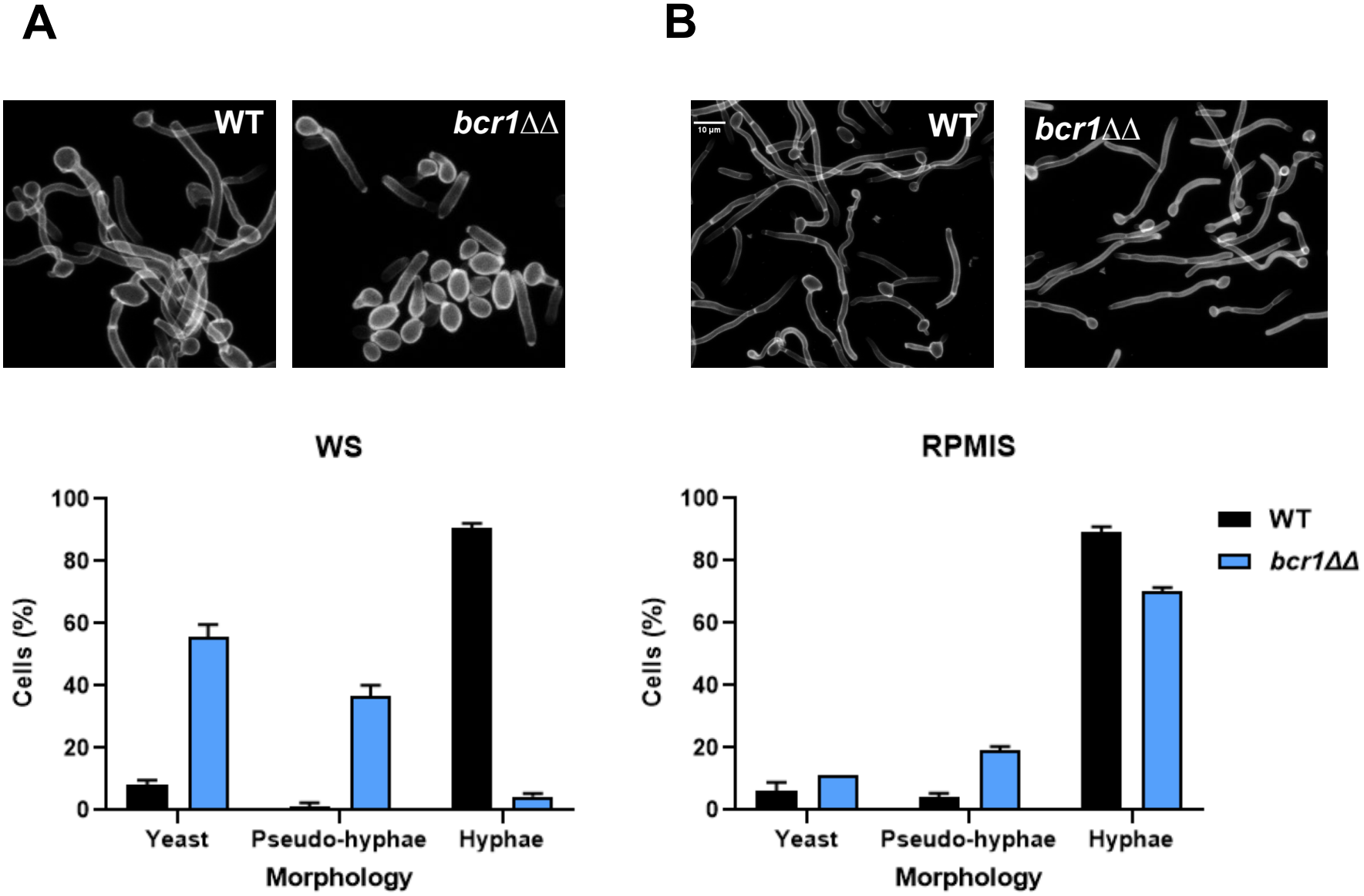
Bcr1 is required for true hyphae formation in WS. A. The *C. albicans* strain SN425 and its corresponding *bcr1*ΔΔ mutant were induced to form hyphae in WS and RPMIS for 4hr at 37°C. Cells were harvested at the indicated time points, fixed, stained with Calcofluor white, and imaged by light and fluorescence microscopy. B. Quantification of the proportion of yeast, pseudohyphae and hyphae for SN425 and the *bcr1*ΔΔ mutant.

Because Haung et al. showed that the role of Bcr1 in biofilm and hyphae formation varies between clinical isolates of *C. albicans* (15), we characterized the filamentation profile of *bcr1*ΔΔ mutants in the same four backgrounds (P76067, P57055, P87, and P75010) studied previously by Huang et al (15). P76067, P57055 and P87 formed hyphae in WS but P75015 did not (Fig.4A-D). P87 and P76067 formed increased number of hyphae compared to P57055. The extent of hyphae formation for these strains in WS showed the same trends previously reported by Haung et al. for induction in RPMIS (15).

**Figure 4.**
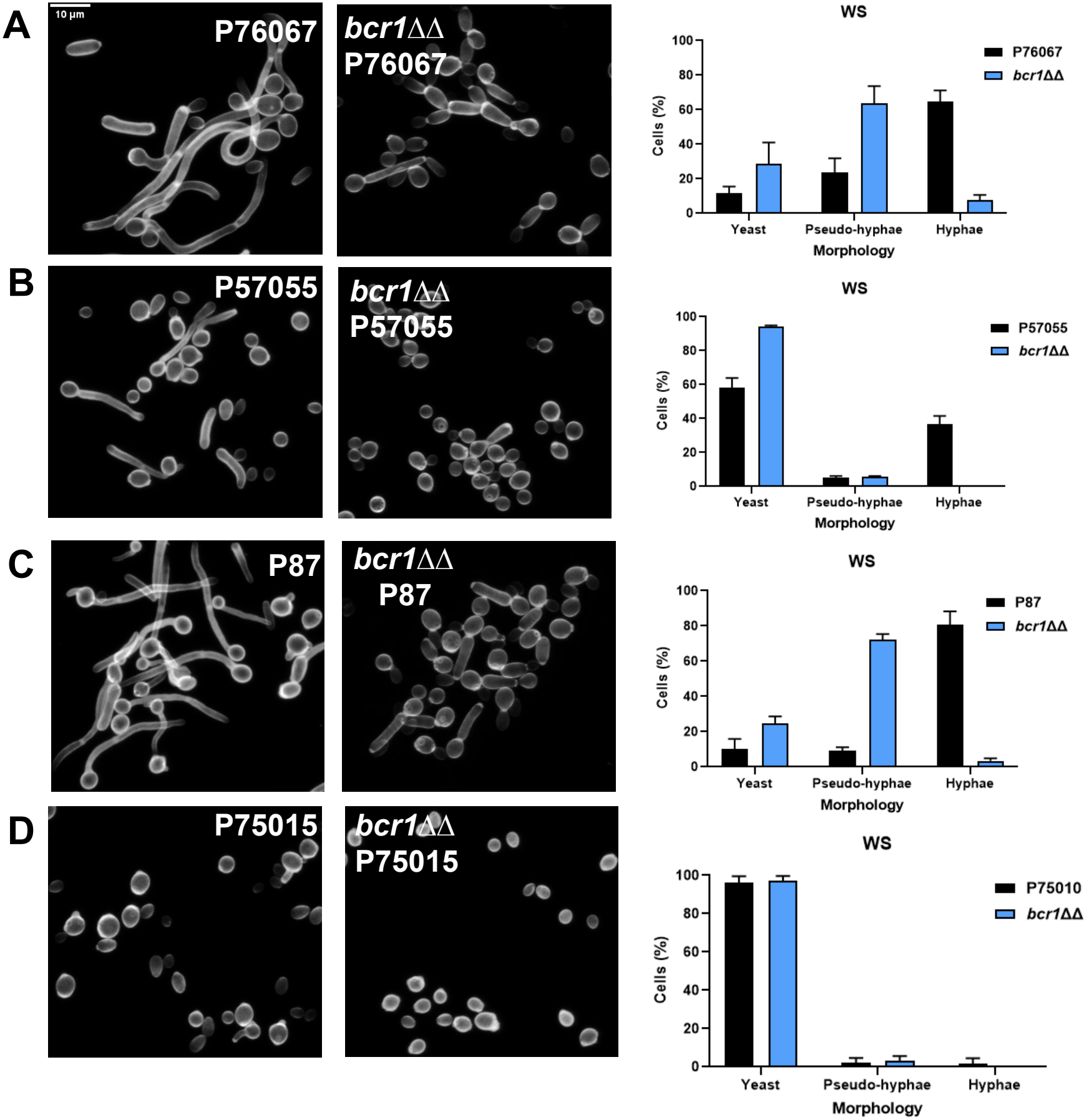
Bcr1 is required for WS-induced hyphae formation in multiple strain backgrounds. A. The indicated *C. albicans* strains and their corresponding *bcr1*ΔΔ mutants were induced to form hyphae in WS and RPMIS for 4hr at 37°C. Cells were harvested at the indicated time points, fixed, stained with Calcofluor white, and imaged by light and fluorescence microscopy. B. Quantification of the proportion of yeast, pseudohyphae and hyphae for each strain and its corresponding *bcr1*ΔΔ mutant.

Deletion of *BCR1* in the strains that formed hyphae in WS led to a large reduction in true hyphae in all three strain backgrounds that formed hyphae (Fig. 4A-C). However, there were distinctions in the relative proportions of yeast and pseudohyphae formed. In the P76067 and P87 backgrounds, the *bcr1*ΔΔ mutant predominantly formed pseudohyphae (Fig. 4A&C). The parental P57055 formed approximately 30% hyphae but very few pseudohyphae (Fig. 4B) and deletion of *BCR1* abolished true hyphae formation. However, in the relatively poor hyphae-forming P57055 strain background, the *bcr1*ΔΔ mutant did not show an increase in pseudohyphae but rather the proportion of yeast was increased further. These data indicate that *BCR1* is required for true WS-induced hyphae formation in multiple *C. albicans* strain backgrounds, supporting the conclusion that Bcr1 may be a general regulator of hyphae formation in WS.

### Bcr1 regulates the expression of TFs required for hyphal initiation in WS

To further characterize the role of Bcr1 in hyphal morphogenesis, we compared the expression profile of the *bcr1*ΔΔ mutant to WT in both WS (Table S2) and RPMIS (Table S3) after 4hr of hyphal induction. Loss of Bcr1 had a substantial effect on gene expression under both conditions (Fig 5A&B), although the total number of downregulated genes was larger in RPMIS (796) than in WS (345). While there was a substantial number of genes that were dependent on Bcr1 in both conditions (Fig. 5C), a large set of genes was dependent on Bcr1 in only one condition or the other. GO term analysis of the genes dependent on Bcr1 in RPMIS and WS identified carboxylic catabolic genes (13, FDR = 0. 008). For example, the glyoxylate cycle-related genes up-regulated in WS (Fig. 2E) were downregulated in the *bcr1*ΔΔ mutant in both WS and RPMIS (Fig. 5D). In RPMIS, the reduced expression of glyoxylate-cycle genes may not lead to consequences because of the much higher concentrations of glucose in RPMIS. On the other hand, the high expression of glyoxylate cycle genes is likely to be more important in the glucose-poor environment of WS.

**Figure 5.**
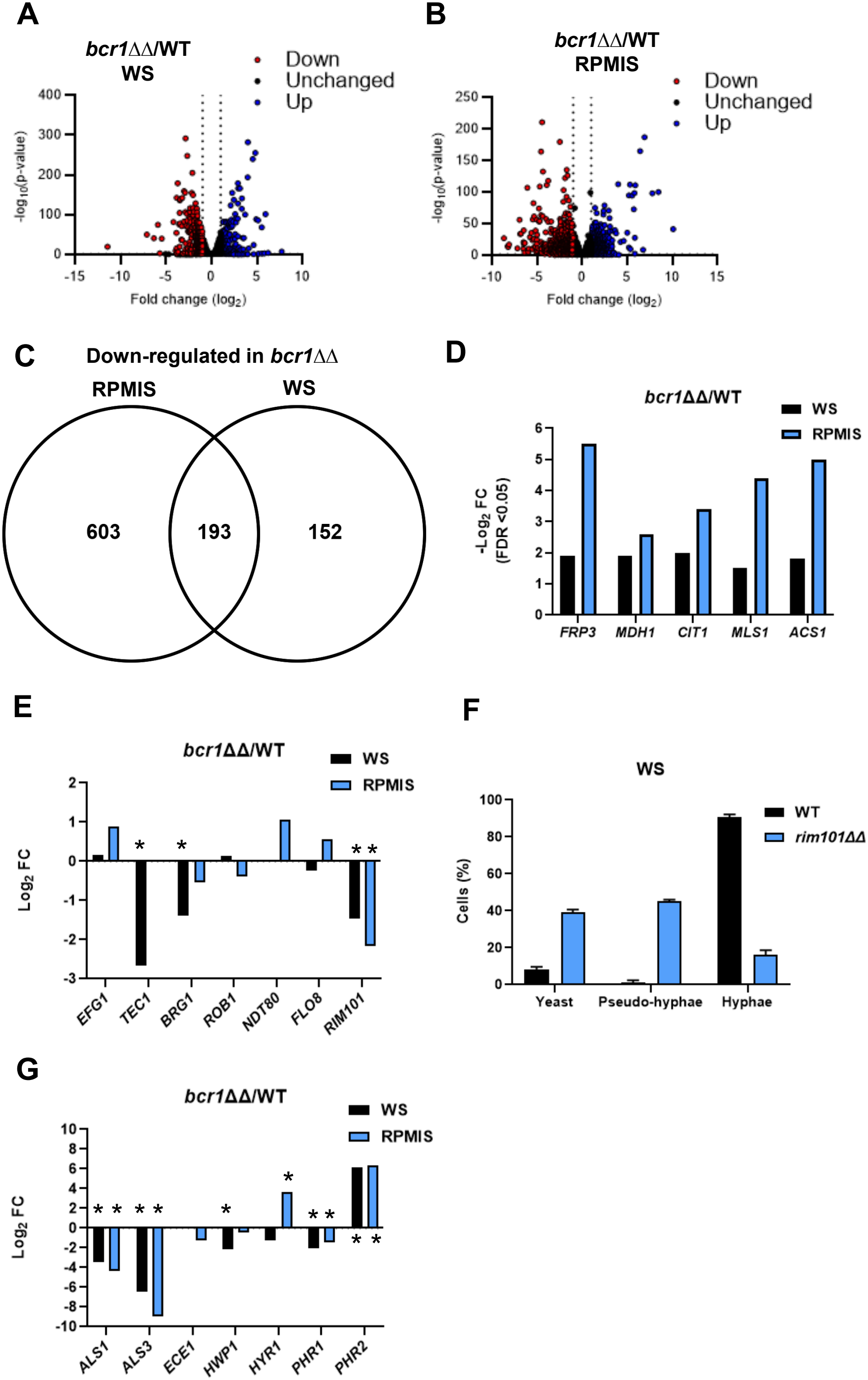
Transcriptional profiling of the *bcr1*ΔΔ mutant identifies Bcr1-dependent hyphae-associated transcription factors. Volcano plots comparing the expression profile of the *bcr1*ΔΔ mutant to WT in WS (A) and RPMIS (B). C. Venn diagram showing the overlap between sets of genes differentially expressed in the *bcr1*ΔΔ mutant to WT during hyphae induction in WS and RPMI at 37°C. D. Comparison of the expression of genes involved in non-glucose carbon metabolism in WT and the *bcr1*ΔΔ mutant. All indicated genes met criteria as DEGs (log2 FC <-1; FDR<0.05). E. Comparison of the expression of hyphae-associated transcription factor genes in WT and the *bcr1*ΔΔ mutant. * = Log 2 CF ± 1 and FDR<0.05. F. Quantification of the proportion of yeast, pseudohyphae and hyphae WT and the *rim101*ΔΔ mutant in WS.

We also examined the effect of the *bcr1*ΔΔ mutation on the expression of TFs involved in hyphal morphogenesis (Fig. 5E). Expression of the master regulator of filamentation, *EFG1*, in *bcr1*ΔΔ mutant was modestly increased in RPMIS but was similar to WT in WS. *TEC1* and *BRG1* were downregulated in the *bcr1*ΔΔ mutant in WS but were within 2-fold of WT in RPMIS (Fig. 5E); both of these TFs are required for hyphae formation in WS (ref). Deletion of *BCR1* did not reduce expression of *ROB1*, *NDT80*, or *FLO8* in either medium; all three of these TFS are required for hyphae formation in WS and RPMIS (11). Expression of *RIM101* was reduced in the *bcr1*ΔΔ mutant under both conditions. Rim101 is required for filamentation in neutral to basic pH (22) which. We had not previously examined the effect of a *RIM101* deletion mutation on WS-induced hyphae formation; as shown in Fig. 5F, the *rim101*ΔΔ mutant forms reduced amounts of hyphae and increased yeast and pseudohyphae in WS.

The effect of Bcr1 on the expression of HSGs varied with the specific gene and medium (Fig.5F). The hypha-induced adhesins *ALS1* and *ALS3* are Bcr1 targets that have been validated both in vitro and in vivo (12, 13) and, consistent with those findings, their expression is strongly reduced in both RPMIS and WS. The gene encoding the secreted toxin candidalysin, *ECE1*, is expressed only in hyphae. Despite the fact that the *bcr1*ΔΔ mutant forms essentially no true hyphae in either condition, *ECE1* is expressed at nearly the same levels as WT (Fig. 5F). A similar pattern is observed for both *HWP1* and *HYR1*. It is important to note that *ECE1*, *HWP1*, and *HYR1* are induced ∼100-1000-fold in hyphae compared to yeast (17). Therefore, 2-4-fold changes in expression observed for these genes in the *bcr1*ΔΔ mutant are unlikely to have biological significance. Therefore, it is interesting that these HSGs are expressed in cultures in which pseudohyphae pre-dominate.

*RIM101* expression was reduced in the *bcr1*ΔΔ mutant under both conditions. Rim101 positively regulates expression of the cell wall glycosidase *PHR1* at neutral to alkaline pH (as these conditions are) and represses expression of *PHR2*, the corresponding isozyme expressed at acidic pH. As shown in Fig. 5G, the pattern of *PHR1/2* expression under both WS and RPMIS supports the conclusion that Rim101 transcriptional activity is reduced in the *bcr1*ΔΔ mutant. While the transcriptional profile of the *bcr1*ΔΔ mutant during hyphae formation does not show the canonical patterns of HSG expression observed for mutants that completely block filamentation such as the *efg1*ΔΔ mutant, it is required for the expression of three TFs that play roles in WS-induced filamentation (11): Tec1, Brg1, and Rim101.

### Bcr1 regulates circuit of hyphae-associated TFs to govern true hyphae formation in WS

To test the hypothesis that reduced expression of Tec1, Brg1, and Rim101 contributes to the effect of the *bcr1*ΔΔ mutant on true hyphae formation, we placed the three Bcr1-dependent TFs under the control of the *TDH3* promoter in the *bcr1*ΔΔ mutant to render their expression independent of Bcr1. We then determined whether heterologous expression of the TFs changed the distribution of morphotypes relative to the *bcr1*ΔΔ mutant in WS. This genetic approach has been used previously in the context of OPC (11). We also placed each of the three TFs under p*TDH3* in the WT strain; under these conditions, pTDH3-driven expression of the TFs had no effect on the proportion of hyphae formed in the WT background (Fig. S1).

Surprisingly, the *pTDH3-TEC1 bcr1*ΔΔ mutant formed reduced numbers of both hyphae and pseudohyphae as well as increased numbers of yeast cells in WS compared to the parental *bcr1*ΔΔ mutant (Fig. 6A). pTDH3-driven expression of *TEC1* in the *bcr1*ΔΔ mutant also reduces hyphae formation in RPMIS, suggesting this is a general phenotype (Fig. 6B). However, the WT strain containing the *pTDH3*-*TEC1* allele did not show reduced filamentation (Fig. S1). Therefore, it appears that increased expression of *TEC1* in the absence of Bcr1 leads to a negative synthetic genetic interaction that interferes with hyphae formation.

**Figure 6.**
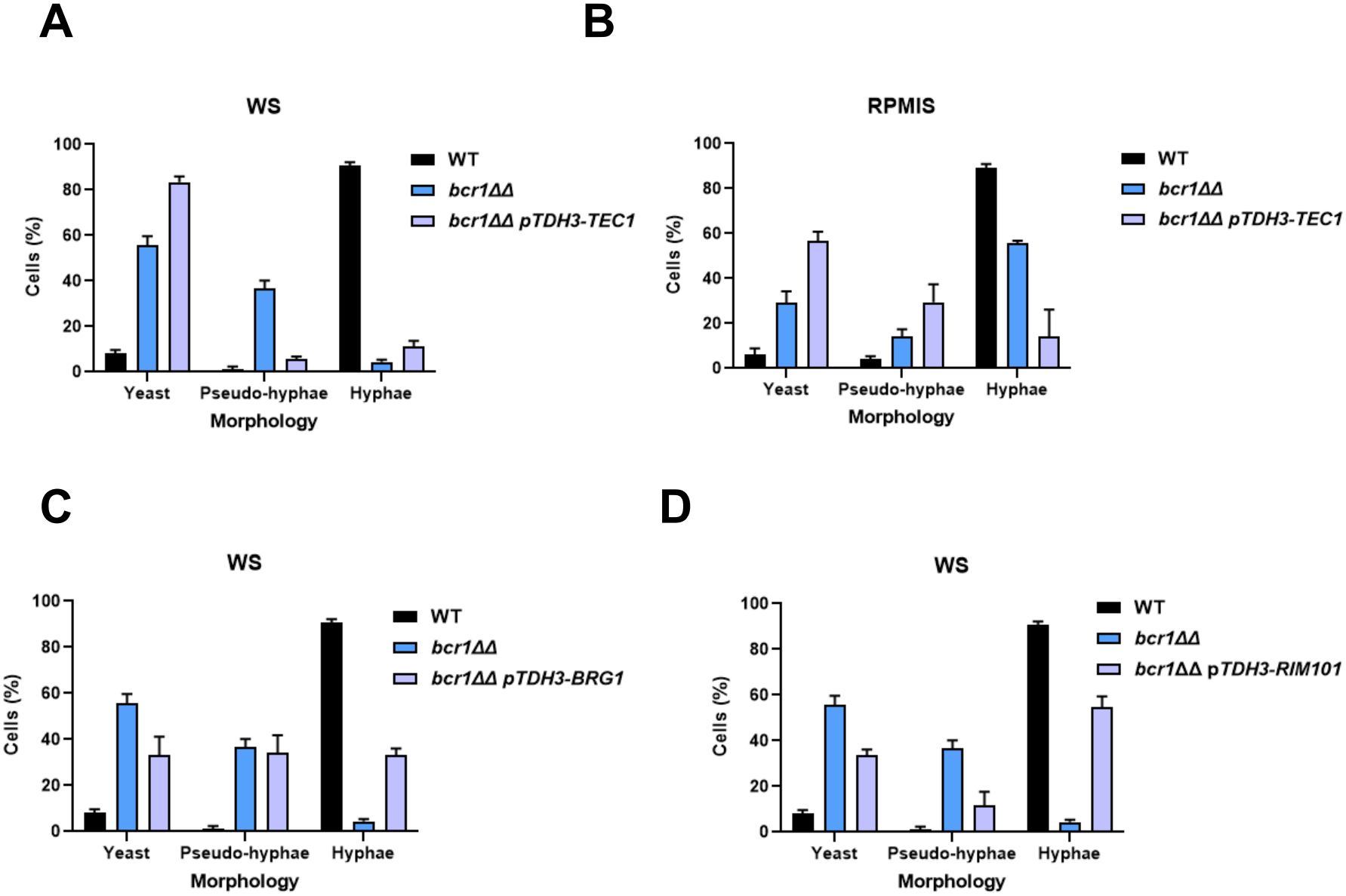
Heterologous expression of *BRG1* and *RIM101* but not *TEC1* partially restores WS-induced hypha formation by the *bcr1*ΔΔ mutant. The indicated *C. albicans* strains were induced to form hyphae in WS (A, C and D) and RPMIS (B) for 4hr at 37°C. Cells were harvested at the indicated time points, fixed, stained with Calcofluor white, and imaged by light and fluorescence microscopy. Heterologous expression of *TEC1* does not rescue hyphae formation in WS (A) and suppresses hypha formation in RPMIS (B). Heterologous expression of *BRG1* (C) and *RIM101* (D) partially restores WS-hypha formation to *bcr1*ΔΔ mutant.

Heterologous expression of either *BRG1* (Fig. 6B) or *RIM101* (Fig. 6C) from the *TDH3* promoter in the *bcr1*ΔΔ mutant lead to increased formation of true hyphae in WS with the p*TDH3*-*RIM101 bcr1*ΔΔ mutant forming slightly higher numbers of hyphae compared to the *pTDH3-BRG1 bcr1*ΔΔ mutant. These results support a model in which Bcr1 regulated expression of *BRG1* and *RIM101* contributes to its role in governing hyphae formation in WS. The levels of true hyphae do not return to that formed by WT indicating that either the expression of the downstream TFs is not returned to WT or that other TFs may contribute to the phenotype.

To address this question, we determined the expression of *RIM101* and *BRG1* in the *bcr1*ΔΔ *TDH3*-*RIM101* and the *bcr1*ΔΔ p*TDH3*-*BRG1* mutant, respectively (Fig. 7A&B); because p*TDH3*-driven expression of *TEC1* did not rescue filamentation in the *bcr1*ΔΔ mutant, we did not pursue further characterization of its expression. *RIM101* expression in the p*TDH3*-*RIM101 bcr1*ΔΔ strain was increased >2-fold relative to the *bcr1*ΔΔ mutant and within 20% of WT expression (Fig. 7A), indicating that reduced expression of *RIM101* is a significant contributor to the reduced true hyphae phenotype of the *bcr1*ΔΔ mutant. *BRG1* expression in the *bcr1*ΔΔ p*TDH3*-*BRG1* mutant was not statistically different from the *bcr1*ΔΔ mutant (Fig 7B) despite the fact that the *pTDH3-BRG1* allele increased the proportion of true hyphae formed relative to the *bcr1*ΔΔ mutant (Fig. 6B).

**Figure 7.**
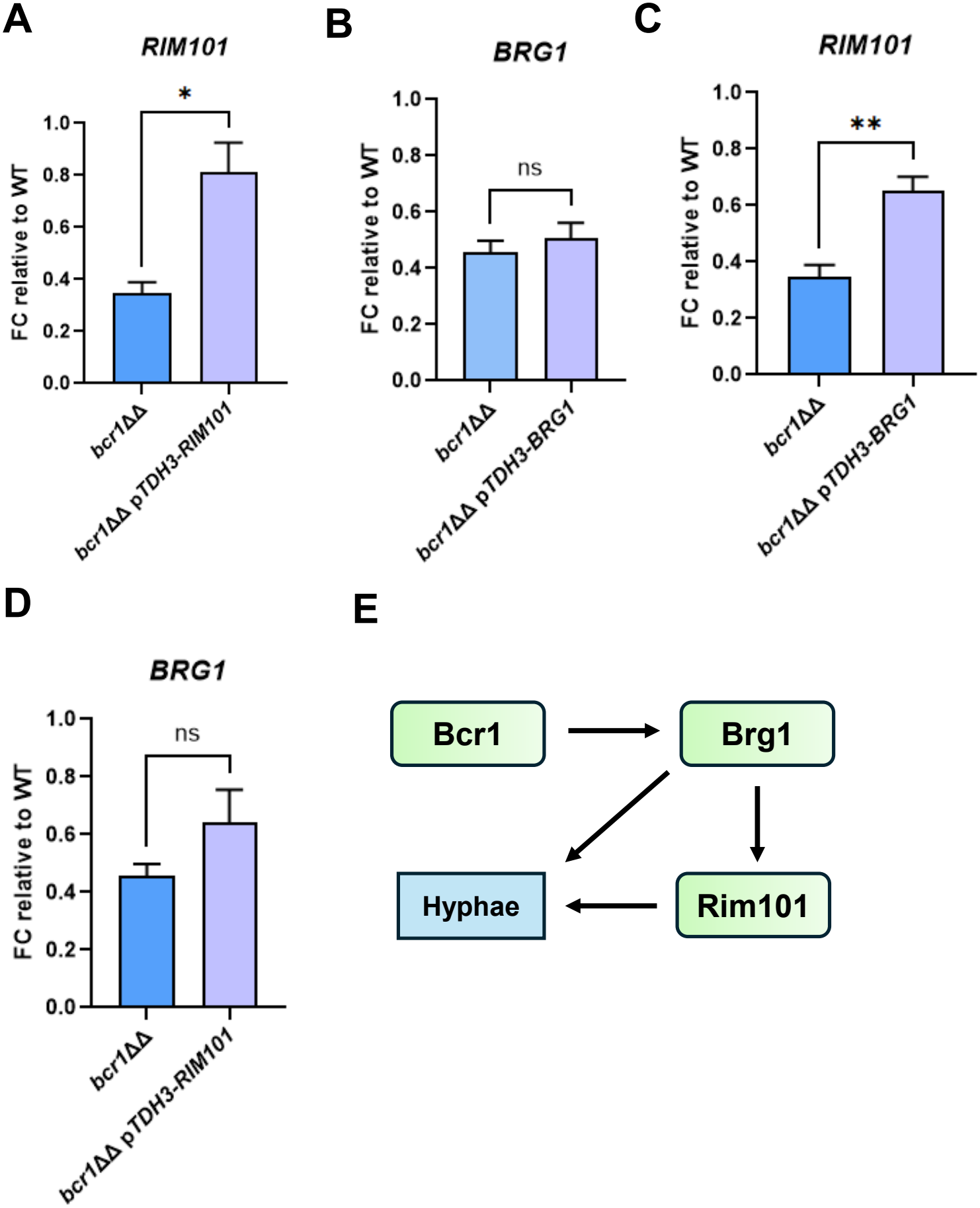
Bcr1 governs WS-induced hypha formation through Brg1 and Rim101. A. Expression of *RIM101* in the p*TDH3*-*RIM101 bcr1*ΔΔ strain and the *bcr1*ΔΔ mutant with each mutant strain normalized to WT. B. Expression of *BRG1* in the p*TDH3*-*BRG1 bcr1*ΔΔ strain and the *bcr1*ΔΔ mutant with each mutant strain normalized to WT. C. Expression of *RIM101* in the p*TDH3*-*BRG1 bcr1*ΔΔ strain and the *bcr1*ΔΔ mutant with each mutant strain normalized to WT. D. Expression of *BRG1* in the p*TDH3*-*RIM101 bcr1*ΔΔ strain and the *bcr1*ΔΔ mutant with each mutant strain normalized to WT. Bars represent the means of three biological replicates with error bars indicating SEM. Statistical significance between groups was determined using Student’s t test (* P<0.05; ** P<0.01). E. Transcription factor circuit proposed for the Bcr1-Brg1-Rim101 pathway based on phenotypic and expression data.

One explanation for this discrepancy is that *BRG1* is constitutively expressed in the *bcr1*ΔΔ p*TDH3*-*BRG1* mutant which is sufficient to increase hyphae formation relative to the *bcr1*ΔΔ mutant. We, therefore, determined the expression of *RIM101* in the *bcr1*ΔΔ p*TDH3*-*BRG1* mutant. Indeed, *RIM101* expression was increased in the *bcr1*ΔΔ p*TDH3*-*BRG1* mutant relative to the *bcr1*ΔΔ mutant (Fig. 7C). This supports the notion that expression of BRG1 from the TDH3 promoter has a functional effect despite the fact we could not detect increased expression relative to the bcr1ΔΔ mutant at the time point we tested. *BRG1* expression was not increased in the p*TDH3*-*RIM101 bcr1*ΔΔ strain (Fig. 7D).

These genetic and transcriptional data suggest that Bcr1 functions in a transcriptional circuit with Brg1 and Rim101 to govern filamentation in WS. The transcriptional and phenotypic data for the heterologous expression strains are consistent with the linear pathway in which Bcr1 functions upstream of Brg1 and Rim101 which, in turn, positively regulates *RIM101* expression (Fig. 7E). It is likely that reduced expression of Tec1 also contributes to the reduced hyphae formation by the *bcr1*ΔΔ mutant but the interaction between Tec1 appears to be more complex. To our knowledge, the regulation of Rim101 by Brg1 and Bcr1 has not previously been described.

## Discussion

*C. albicans* is an important cause of oral disease in humans. Despite that fact, little is known about how the environment of the oral cavity affects the regulation and expression of *C. albicans* virulence traits. To begin to address this knowledge gap, we characterized the morphological and transcriptional responses of *C. albicans* to WS. We can make two general conclusions regarding similarities and differences of WS- and RPMIS-induced filamentation. First, the initiation of filamentation occurs with a similar tempo in both media, suggesting that the different environments have little effect on processes that begin hypha formation. Second, the hyphal maintenance or elongation phase is abbreviated or less robust in WS compared to RPMIS. The reduced length of hyphae induced in WS compared to RPMIS is reflected in the low expression of *HGC1* and *UME6* at 240 minutes (Fig. 2F). Both Hgc1 and Ume6 are key regulators of the hyphal elongation and deletion of those genes results in cells that initiate hypha formation but arrest with shortened filaments (16).

An open question raised by these observations is, what about WS leads to shorter filaments? The transcriptional profiles of *C. albicans* in WS and RPMIS indicate that genes associated with growth in the presence of non-glucose carbon sources are upregulated in WS relative to RPMIS (Fig. 2E). This is consistent with the low concentrations of glucose in saliva. Therefore, it is possible that the low nutrient environment presented by WS reduces the amount of energy to support growth/filamentation. It is also conceivable that the elongation process is slowed in WS and that hyphae with lengths similar to those observed in RPMIS may have formed at longer induction times. We attempted to address this possibility but the hyphal mass becomes so adherent that it is difficult to quantitate hyphal length accurately; in addition, ultrasonication led to broken hyphae which confounded the results. Our transcriptional data, however, suggests that this possibility is less likely. Specifically, hyphae-associated hyphal transcriptional program is essentially complete in WS by 240min with the expression of both the regulators of elongation and HSGs (Fig. 2F-H) reduced dramatically in WS-induced hyphae compared to RPMIS-induced hyphae.

Our results differ somewhat from a previous report that saliva induces *C. albicans* to undergo hyphae-to-yeast transition (23). The conditions used in those experiments differed substantially from what we used in this work; specifically, they used a 1:1 mixture of saliva and RPMI medium to induce different strain for 17hr. Subsequently, they found that the salivary protein statherin induces the transition of *C. albicans* to yeast growth after prolonged incubation in WS or parotid saliva. This work did not, however, directly assess whether hyphae were initially formed but then underwent hyphae-to-yeast transition. Indeed, prolonged incubation in hyphae inducing conditions eventually leads to a hyphae-to-yeast transition in standard medium (24); thus, the statherin may accelerate that process. Our work clearly indicates that *C. albicans* form high in WW. We tested multiple *C. albicans* isolates including an oral isolate, P87, and it underwent robust filamentation.

The initiation of filamentation in WS proceeds with similar temporal dynamics as RPMIS, which is a strong inducer of filamentation (17). However, the lengths of the filaments are significantly shorter in WS compared to RPMIS (Fig. 1B). This correlates with reduced expression of Ume6 and Hgc1 (Fig 2F), two key regulators of hyphal extension, and suggests that the hyphal maintenance program terminates earlier in WS than it does in RPMIS. Although we clearly do not have detailed information regarding the exact mechanism of this distinction, one possible explanation is that RPMIS contains glucose while the major carbon source in WS is acetate which is an energetically poor carbon source. Consistent with that potential explanation, glycolytic genes are downregulated in WS while acetate and two-carbon metabolic genes such as those in the glyoxylate pathway are upregulated (Fig. 2D&E). It is important to consider that, like all parts of the GI tract, the nutrient state of the oral cavity, and saliva, varies with meals and hence these data must be considered as a type of baseline state.

In general, Bcr1 has not been considered to be an important transcriptional regulator of hyphae formation; however, it plays an important role in biofilm formation and is less virulent in multiple models of oral infection. Under standard in vitro conditions such as RPMIS, filament formation of *bcr1*ΔΔ mutants in SC5314-derived strain backgrounds have been reported to be indistinguishable from wild type by multiple groups (14, 15); a finding we observed as well (Fig. 3B). Guan et al. found that Bcr1 acts as a repressor of filamentation in opaque cells (25). In their characterization of Bcr1 in multiple clinical isolates, Haung et al. found that the *bcr1*ΔΔ mutant in the clinical isolates P57055 and P87 formed fewer hyphae with reduced hyphal lengths while the same mutation in P76067 and SC5314 had no effect on hyphal characteristics. This indicated that the role of Bcr1 in hyphal filamentation was strain dependent.

Huang et al. further showed that *BRG1* expression was reduced in the *bcr1*ΔΔ mutants of P57055 and P87 but not in the Bcr1-independent strains P76067 and SC5314 (15). Heterologous expression of *BRG1* in the P57055 *bcr1*ΔΔ mutant increased both hyphal length and proportion of hyphae. Our results are consistent with the findings of Haung et al (15). Specifically, we have identified conditions, WS, in which strains with Bcr1-independent hyphae formation in RPMIS become Bcr1-dependent. Furthermore, the inability to form hyphae in WS is also associated with reduced *BRG1* expression in the *bcr1Δ*Δ mutant. Together, these data provide additional support for the conclusion that Bcr1 is environmental context dependent regulator of hyphae formation and that Bcr1-dependent hyphae formation is operative in an infection relevant setting.

We also found that *RIM101* functions downstream of Bcr1 and Brg1 in WS. While a role for neither Bcr1 nor Brg1 in the regulation of *RIM101* has previously been described, examination of previously reported chromatin immunoprecipitation (ChIP) data provided additional support for the Bcr1-Brg1-Rim101 pathway (Fig. 7E). Specifically, Nobile et al. (14) found that Bcr1 is enriched at the promoter of *BRG1* and Brg1, in turn, is enriched at the promoter of *RIM101*. Bcr1, on the other hand, was not found to be enriched at the *RIM101* promoter. While this model is both the most parsimonious and consistent with our genetic interaction data, we cannot completely rule out a more complex set of feed-forward connections between the three TFs.

Indeed, our data also indicates that the relationship between Tec1 and Bcr1 may be more complex than previously recognized. In their initial characterization of Bcr1, Nobile and Mitchell showed that Tec1 regulates the expression of *BCR1* (26). Under biofilm conditions, Nobile et al Tec1 and Bcr1 bind each other’s promoter. Additionally, deletion of *BCR1* reduces *TEC1* expression and vice-versa, indicating a co-regulatory relationship. Our observation that heterologous expression of *TEC1* in the *bcr1*ΔΔ reduces hyphae formation suggests that expression of *BCR1* and *TEC1* must be balanced in order that the hyphal morphogenesis program can proceed. Since the suppression of hyphae formation by *pTDH3*-driven expression of TEC1 occurs under Bcr1 independent conditions, it further suggests that Bcr1 may play role in hyphal morphogenesis under those conditions as well through its interaction with Tec1.

*BCR1* deletion reduces virulence in models of oropharyngeal candidiasis and denture stomatitis, but the contribution of saliva-dependent morphogenesis to those phenotypes remains unresolved. Our earlier OPC study showed that *bcr1ΔΔ* cells retain substantial filamentation in infected oral tissue. The strong defect observed in saliva therefore does not establish a general inability to form hyphae during infection. One possibility is that defective true hyphal formation during saliva exposure influences events preceding or accompanying epithelial contact, while tissue-associated cues permit filamentation through other regulatory routes. Whether this affects the proposed hyphal invasion pocket is a hypothesis for future investigation; Bcr1-dependent adhesion and other host interactions may also contribute to its role in oral infection.

Together, these findings show that saliva exposure reveals a strong requirement for Bcr1 in true hyphal morphogenesis across multiple *C. albicans* backgrounds. Genetic suppression and expression analyses implicate Brg1 and Rim101 in this response. These findings demonstrate how an oral environmental medium can reveal regulatory requirements that are less apparent under standard hypha-inducing conditions.

## Materials and methods

### Microbiological methods

The reference and the *bcr1*ΔΔ mutant strain used in this study are derived from the *Candida albicans* SN genetic background. The *C. albicans* clinical isolates and the *bcr1*ΔΔ mutant strains were generously provided by the Mitchell lab (15). Prior to each experiment, strains were grown overnight at 30^0^ C in yeast extract-peptone-dextrose (YPD) medium, prepared according to the standard protocols. Whole human saliva was purchased from Innovative Research. Aliquots of the WS were frozen and used to limit freeze thaw cycles to two.

### Strain construction

Standard lithium acetate transformation methods were used to generate additional constructs. The oligonucleotide used to construct these strains are listed in Table S4. To generate *pTDH3-TEC1*, the constitutive *TDH3* promotor was introduced upstream of *TEC1* coding sequence in the SN425 (reference strain) and the *bcr1*ΔΔ mutant background. The *TDH3* promoter was amplified from plasmid pCJN542 (11) using primer pairs TEC1.P1 and TEC1.P2 containing homologous sequences corresponding to the 5’ untranslated region and the region downstream of the *TEC1* start codon. Same strategy was used to generate strains expressing *RIM101*, *BRG1*, or *PHR1* under the control of the constitutive *TDH3* promotor. The *TDH3* promotor was amplified from plasmid pCJN542 using gene specific primer pairs RIM101.P1/P2, BRG1.P1/P2, and PHR1.P1/P2, respectively. The correct integration of the resultant strains was confirmed by gDNA.

### *In vitro* hyphal induction

*In vitro* hyphae induction was carried out as described previously. Briefly, strains were incubated overnight in YPD at 30°C, harvested, and diluted into RPMI + 10% serum or WS (Innovative Research) at 1:50 ratio and incubated at 37^0^ C for 4 hours. For time course experiment examining *ALS3* and *ECE1* expressions, cultures were induced with RPMIS or WS and aliquots were collected at the indicated time points.

### Microscopy

Following hyphal induction, cells were examined directly by light microscopy or fixed with formaldehyde for subsequent analysis. Fixed samples were washed twice with phosphate-buffered saline (PBS) and stained with calcofluor white for 5 min in the dark (CFW, 10μg/ml) to visualize the fungal cell wall and septa. Excess unbound CFW was removed by washing the samples twice with PBS, followed by resuspension in PBS for imaging. Fluorescence images were acquired using a Leica TCS SP8 confocal microscope and using a 63x objective. The collected images were subsequently processed by sum projection using ImageJ software. Representative photomicrographs were selected from three independent biological replicates, with at least 100 cells examined per replicate.

### *In vitro* RNA extractions

*In vitro* RNA extraction was carried out as described previously (17). Briefly, RPMIS or WS induced cells were collected after 4hr induction at 37°C. For time-course analysis of *ALS3* and *ECE1* expressions, cells were collected at the indicated time points following hyphal induction in either RPMIS or WS. Samples were centrifuged at 10,000 rpm for 2 min at room temperature and total RNA was isolated using the MasterPure Yeast RNA Purification Kit according to the manufacturer’s protocol. Purified RNA was subsequently reverse-transcribed into cDNA using iScript cDNA synthesis kit (Bio-Rad).

### RNA sequencing

Total RNA (>2µg per sample) was submitted to Azenta Life Sciences for standard RNA-Seq next-generation sequencing. The RNA samples were quantified using Qubit 3.0 Fluorometer (Life Technologies, Carlsbad, CA, USA) and RNA integrity was checked using Agilent TapeStation 4200 (Agilent Technologies, Palo Alto, CA, USA). RNA sequencing libraries were prepared using the NEBNext Ultra II RNA Library Prep Kit for Illumina using manufacturer’s instructions (NEB, Ipswich, MA, USA). Briefly, mRNAs were initially enriched with Oligod(T) beads. Enriched mRNAs were fragmented for 15 minutes at 94°C. First strand and second strand cDNA were subsequently synthesized. cDNA fragments were end repaired and adenylated at 3’ends, and universal adapters were ligated to cDNA fragments, followed by index addition and library enrichment by PCR with limited cycles. The sequencing library was validated on the Agilent TapeStation (Agilent Technologies, Palo Alto, CA, USA), and quantified by using Qubit 3.0 Fluorometer (Invitrogen, Carlsbad, CA) as well as by quantitative PCR (KAPA Biosystems, Wilmington, MA, USA).

The sequencing libraries were multiplexed and clustered onto a flowcell on the Illumina NovaSeq instrument according to manufacturer’s instructions. The samples were sequenced using a 2x150bp Paired End (PE) configuration. Image analysis and base calling were conducted by the NovaSeq Control Software (NCS). Raw sequence data (.bcl files) generated from Illumina NovaSeq was converted into fastq files and de-multiplexed using Illumina bcl2fastq 2.20 software. One mis-match was allowed for index sequence identification. Paired-end Illumina sequence read files were evaluated for quality and the absence of adaptor sequence using FastQC (https://www.bioinformatics.babraham.ac.uk/projects/fastqc/). Read files were mapped to C. albicans reference genome SC5314 v68 (FungiDB) using samtools-1.16.1 and gene transcript expression was quantified using FeatureCounts v2.0.1 (27). Differential expression fold change, Wald test p values, and Benjamini-Hochberg adjustment for multiple comparisons were determined using DESeq2. Principle component analysis was performed on regularized log transformed gene counts to confirm the absence of batch effects.

### RT-qPCR analysis of TF expression

To assess expression levels of *ALS3*, *ECE1*, and TF expression in the *TDH3* promotor-driven strains, RT-qPCR was performed as previously described (17). Transcript levels of *ECE1*, *ALS3*, *BRG1* and *RIM101* were quantified and normalized to *ACT1*. Relative expressions were determined using ΔΔ*C*_*T*_ method, with the appropriate reference strain. Three independent biological replicates were analyzed, each with three technical replicates, and the results are expressed as the mean ± SEM. Statistical significance in TF expression analysis was determined using Student’s *t*-test.

### Software

Graph Pad prism (V. 11.0.0) was used to plot data and to perform statistical tests. All image analysis was carried out using ImageJ software. The dot plots were generated using the online tool SRplot (https://www.bioinformatics.com.cn/srplot).

## Acknowledgements

This work was supported by NIH grants 5 R01DE034383 (HK) and, in part, 5 R01AI177254 (DJK).

## Supplemental Materials

**Figure S1.**
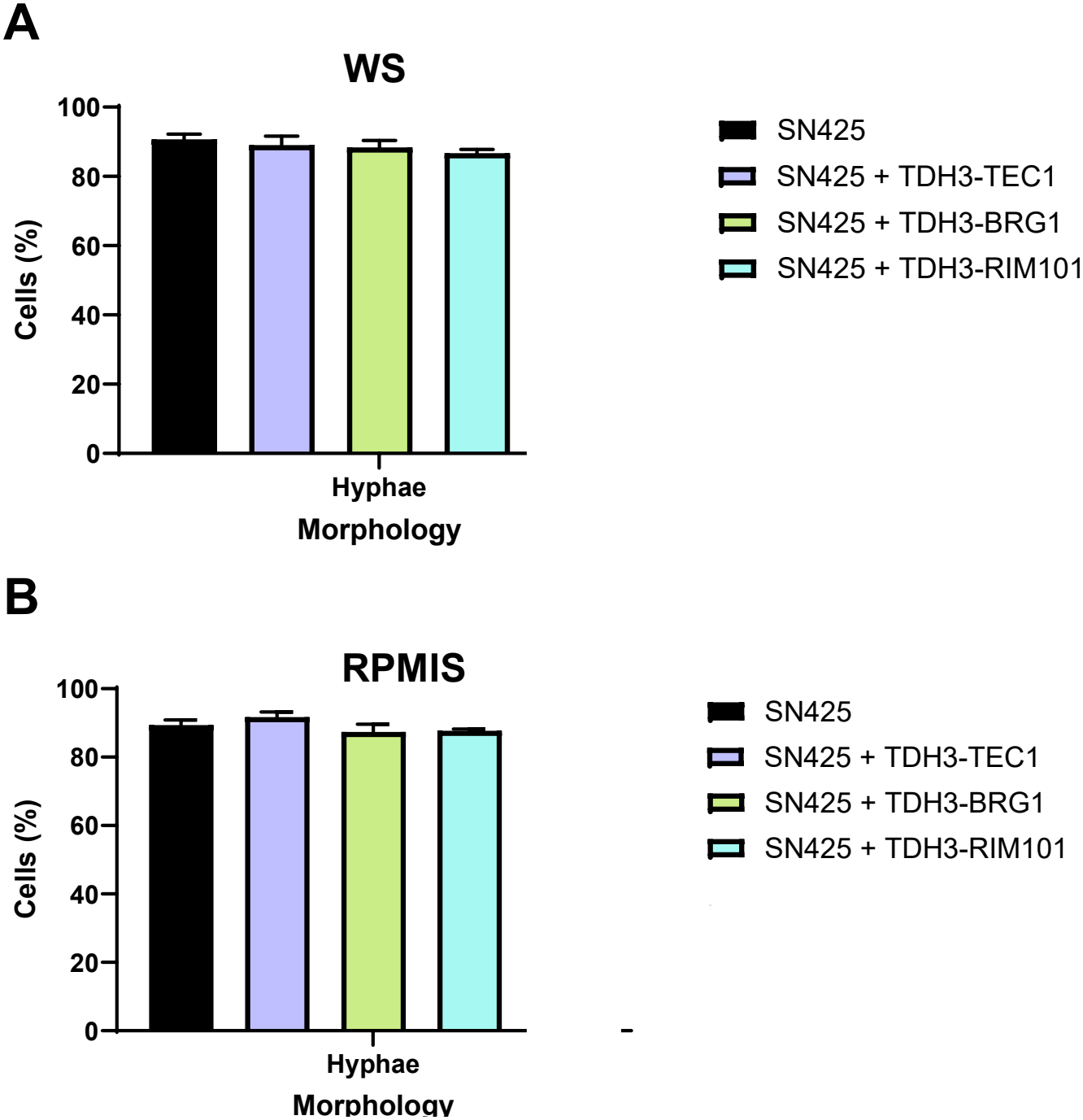
Heterologous expression of *TEC1*, *BRG1*, or *RIM101* has no effect on filamentation of WT. The indicated *C. albicans* strains were induced to form hyphae in WS (A) and RPMIS (B) for 4hr at 37°C. Cells were harvested at the indicated time points, fixed, stained with Calcofluor white, and imaged by light and fluorescence microscopy.

**Table S1. RNA sequencing data comparing the expression of WT in RPMIS and WS after 4hr at 37°C.**

**Table S2. RNA sequencing data comparing the expression of WT and the *bcr1*ΔΔ mutant in RPMIS after 4hr at 37°C.**

**Table S3. RNA sequencing data comparing the expression of WT and the *bcr1*ΔΔ mutant in WS after 4hr at 37°C.**

**Table S4. Sequences of oligonucleotides used in this work.**

